# S100a11 regulates calcium homeostasis, bone mineralization, and adaptive epithelial growth

**DOI:** 10.64898/2026.11.30.770228

**Authors:** Shang-Wu Shih, Hui Xu, Cunming Duan

## Abstract

The textbook model of transcellular Ca²⁺ transport involves apical entry through TRPV5/6, calbindin-facilitated cytosolic diffusion, and basolateral extrusion. However, canonical calbindin genes are absent in epithelial Ca²⁺-transporting cells (ECaCs) in many species, suggesting unidentified Ca²⁺ transport regulators. Here, cross-species single-cell transcriptomic analyses revealed specific expression of S100a11, a conserved EF-hand Ca²⁺ binding protein, in ECaCs of zebrafish, Atlantic salmon, and West African lungfish. Genetic disruption or pharmacological inhibition of S100a11 in zebrafish increased cytosolic Ca²⁺ levels in ECaCs, reduced whole-body calcium content and impaired skeletal mineralization, supporting its roles in Ca²⁺ transport, calcium homeostasis, and bone mineralization. Interestingly, S100a11 deficiency impaired low Ca²⁺ stress-induced adaptive ECaC proliferation and attenuated Akt signaling. Akt activation restored adaptive proliferation in S100a11-deficient animals, suggesting a functional S100a11-Akt axis. These findings identify S100a11 as a novel Ca²⁺ transport regulator that links intracellular Ca²⁺ trafficking with adaptive epithelial growth in response to Ca²⁺ deficiency.

## Introduction

Calcium (Ca²⁺) is an essential element for animal life, playing crucial roles in a wide range of cellular and physiological processes, including neuronal activity, muscle contraction, endocrine and exocrine secretion, bone mineralization, and intracellular signaling (Clapham, 2007; Luan & Wang, 2021; Matikainen et al., 2021). Because calcium cannot be synthesized de novo, animals must obtain it from their external environment to maintain calcium homeostasis (Lall & Kaushik, 2021). While calcium is acquired primarily through intestinal absorption calcium in terrestrial mammals, aquatic animals such as fish obtain calcium through dietary absorption in the intestine as well as by direct uptake of Ca²⁺ from the surrounding water in the adult gills, and in skin during early development (Deluque et al., 2025; Lall & Kaushik, 2021; Lin & Hwang, 2016). In all cases, calcium acquisition is carried out by specialized epithelial cells through two principal pathways: transcellular transport and paracellular transport. The transcellular transport pathways in particular provides a highly regulated mechanism for controlling calcium uptake (Duan, 2026; Hoenderop et al., 2005; Lin & Hwang, 2016). In response to calcium deficiency, animals often upregulate key genes in the transcellular transport pathway and increases Ca²⁺-transporting epithelial cell number as an adaptive response (Dai et al., 2014; Han et al., 2022; Lieben et al., 2010; Shahsavarani & Perry, 2006). Understanding the transcellular transport pathway and how it is regulated and adapted to changing calcium availability is fundamental to understanding calcium homeostasis.

The textbook model of transcellular Ca²⁺ transport involves the apical entry of Ca²⁺ via the transient receptor potential cation channel subfamily V member 5 or 6 (TRPV5/6), intracellular Ca²⁺ buffering and facilitated diffusion by calcium-binding protein calbindin-D9k (encoded by *S100G*) and calbindin-D28k (encoded by *CALB1*), and basolateral Ca²⁺ extrusion via Na⁺/Ca²⁺ exchangers (NCX) and plasma membrane Ca²⁺-ATPases (PMCA) (Hoenderop et al., 2005). This widely accepted dogma, however, is primarily based on mammalian studies. Recent genomics studies have found that the S100G gene belongs to the evolutionarily young S100 family, and a S100G orthologue is not found in many non-mammalian genomes, including invertebrates, nonvertebrate chordates, jawless vertebrates, teleost fishes, amphibians, and a subset of reptiles and avian species (Hernández-Díaz et al., 2021; Kraemer et al., 2008; Wheeler et al., 2016; Zhang et al., 2019; Zimmer et al., 2013). The *CALB1* gene is present in most vertebrate genomes but it has divergent tissue expression patterns among vertebrates. While *CALB1* mRNA is prominently expressed in mammalian nephron, it is mainly expressed in the intestine in avians and reptilians. In many teleost fish, this gene is not expressed in intestine or kidney (Christakos et al., 2020; Eisner et al., 2023; Parmentier et al., 1987). These observations suggest that the existence of unknown transcellular Ca²⁺ transport mediator(s).

Among non-mammalian vertebrates, transcellular Ca²⁺ transport has been extensively studied in teleost fishes (Lin & Hwang, 2016). Teleosts, the largest and most diverse vertebrate group, inhabit aquatic environments in which Ca²⁺ availability varies widely and they rely on specialized mitochondria-rich epithelial cells known as ionocytes for ion transport and acid-base balance (Duan, 2026; Flik et al., 1995; Hwang, 2009; Zhang et al., 2026). Zebrafish, for examples, have 4 types of ionocytes, including Na⁺/K⁺-ATPase-rich cells (NaR cells, responsible for Ca²⁺ uptake), Na⁺/Cl⁻ cotransporter-expressing cells (NCC cells, responsible for NaCl uptake), H⁺-ATPase-rich cell (HR cells, responsible for H^+^ secretion/Na^+^ uptake/ammonia excretion) and potassium-secreting (KS) cells (Shih & Hwang, 2024). These cells are located in the gills in the adult zebrafish. In larval stage, they are distributed on the yolk-sac epithelium and zebrafish larvae are often used as animal models to study ionocyte development and function due to the easy accessibility (Hwang, 2009; Hwang & Chou, 2013). Functional studies suggest that NaR cells mediates Ca²⁺ uptake and possess major components of the transcellular Ca²⁺ transport pathway, including the apical Trpv6 channels, the basolateral Ncx1b and Pmca2 (Duan, 2026; Flik et al., 1995; Hwang, 2009; Lin & Hwang, 2016; Vanoevelen et al., 2011). Like many other non-mammalian vertebrates, zebrafish genome lacks an identifiable S100G ortholog (Zhang et al., 2019). Additionally, the calb1 gene is not expressed in NaR cells (Lin & Hwang, 2016; Sur et al., 2023). When facing with low calcium stress, NaR cells undergo adaptive proliferation to increase their number at the epithelial surface in order to increase Ca²⁺ uptake (Dai et al., 2014; Liu et al., 2017; Liu et al., 2018). This adaptative NaR cell proliferation has been linked to Trpv6-mediated Ca²⁺ influx (Xin et al., 2019) but the intracellular Ca²⁺ binding protein(s) involved is unknown.

In this study, we performed cross-species single-cell transcriptomic analyses and discovered that S100 calcium-binding protein a11 (S100a11), a structurally conserved EF-hand Ca²⁺-binding protein, is highly enriched in Ca²⁺-transporting epithelial cells in zebrafish, Atlantic salmon, and West African lungfish. Genetic disruption or pharmacological inhibition of S100a11 in combination with in vivo Ca²⁺ imaging and biochemical assays in zebrafish reduced cytosolic Ca²⁺ levels and impaired body calcium balance in vivo, establishing S100a11 as a key component of the transcellular Ca²⁺ transport pathway. Interestingly, S100a11 deficiency also impaired low Ca²⁺-induced NaR cell adaptive proliferation by altering Akt signaling.

## Results

### S100a11 is a conserved EF-hand protein exclusively expressed in Ca²⁺-transporting epithelial cells in bony vertebrates

Analysis of available zebrafish adult gill scRNA-seq datasets have identified 4 transcriptionally distinct population of ionocytes, including HR cells, NCC cells, KS cells, and NaR cells (Fig. 1A). Consistent with the functional role of NaR cells in transcellular Ca²⁺ transport, *trpv6*, *slc8a1* (Na^+^/Ca^2+^ exchanger 1), *atp2b1a* (plasma membrane Ca^2+^ ATPases) and *atp1a1a.1* (Na^+^/K^+^ ATPase) transcripts are robustly and selectively expressed in NaR cells, but not in other 3 ionocyte types (Fig. 1B). In addition, *igfbp5a* and *papp-aa*, 2 additional maker genes of NaR cells (Liu et al., 2020; Liu et al., 2018), are also enriched in the NaR cell cluster (Fig. 1B). *s100a11*, which encodes an EF-hand protein (Kraemer et al., 2008; Réty et al., 2000), is highly enriched in NaR cells (Fig. 1B and Fig. S1A). In comparison, the canonical calbindin-D28k transcripts (*calb1*) and two related genes *calb2a* and *calb2b* transcripts were not detected in NaR cells (Fig. S1B-D). Analysis of a zebrafish larval scRNA-seq dataset yielded essentially similar results (Fig. 1C-D; Fig. S1E-I). Data mining of adult zebrafish tissue datasets revealed that *s100a11* mRNA is exclusively expressed in the gills (Fig. 1E). *In situ* hybridization using Tg(igfbp5a:GFP) fish, in which NaR cells are labeled by GFP expression (Liu et al., 2017), confirmed the exclusive expression of *s100a11* mRNA in NaR cells (Fig. 1F). These findings suggest that *s100a11* is specifically and highly expressed in Ca²⁺-transporting NaR cells in adult and larval zebrafish.

**Fig. 1.**
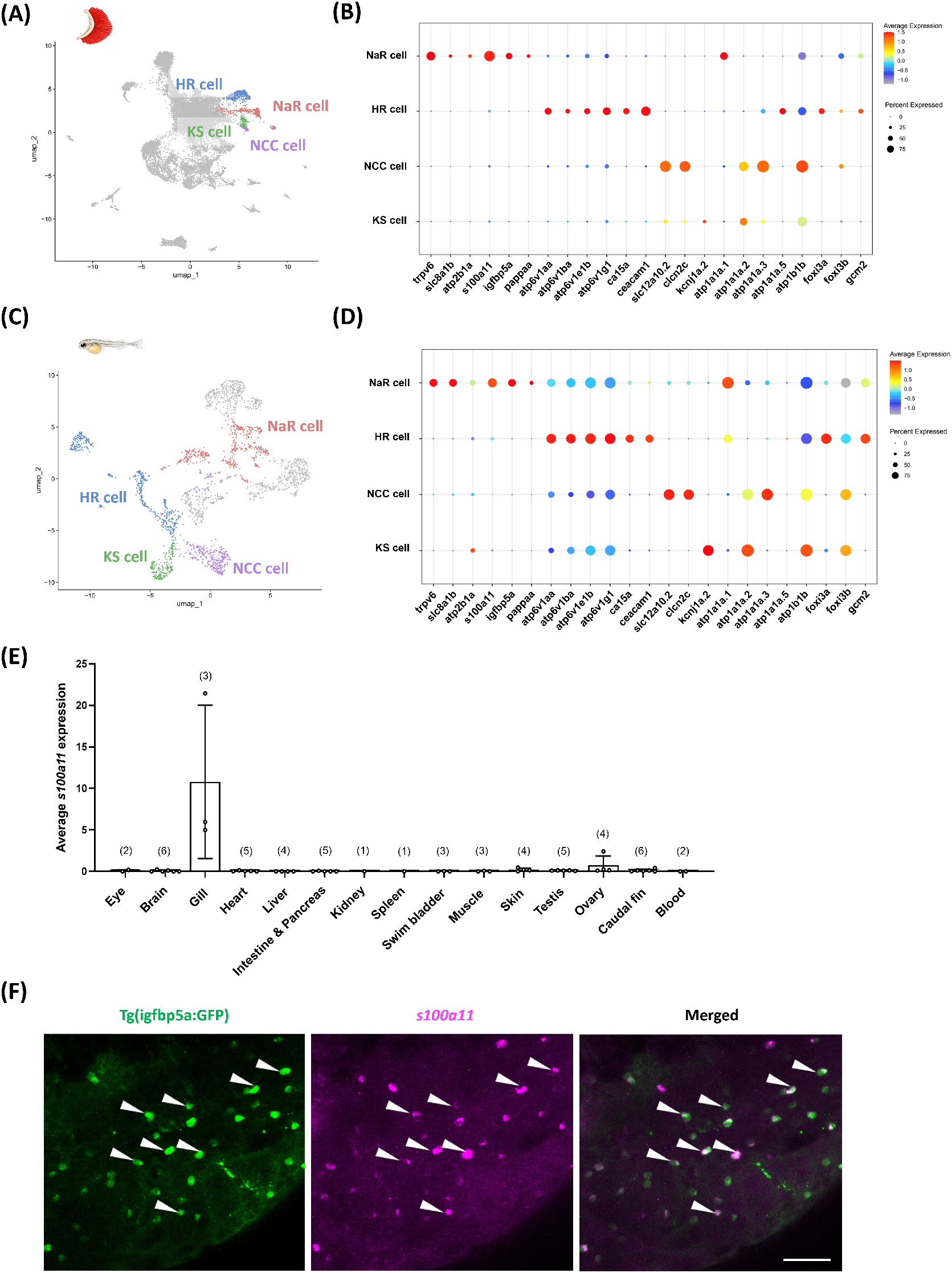
*s100a11* transcripts are specifically expressed in epithelial Ca²⁺-transporting NaR cells in adult and larval zebrafish. (A) Uniform manifold approximation and projection (UMAP) visualization of the adult zebrafish gill cell atlas. Each dot represents a single cell. The four ionocyte clusters are highlighted and indicated: NaR cell, Na⁺/K⁺-ATPase-rich cell; HR cell, H⁺ ATPase-rich cell; NCC cell, Na⁺/Cl⁻ cotransporter-expressing cell; and KS cell, K⁺-secreting cell. (B) Dot plot showing enriched gene expression in the four ionocyte populations in adult zebrafish gills. (C) UMAP visualization of the ionocyte clusters (sub-set of Fig.S1E) in zebrafish embryos and larvae. (D) Dot plot showing enriched gene expression in the four ionocyte populations in zebrafish embryos and larvae. (E) *s100a11* transcripts are specifically expressed in adult zebrafish gills. Mean *s100a11* transcript levels were calculated from 55 adult tissue samples in GSE130487. Each point represents an individual sample, and the numbers in parentheses indicate the number of samples analyzed for each tissue. Data are presented as mean ± SEM. (F) Whole-mount fluorescence *in situ* hybridization analysis of *s100a11* mRNA in 5-days-post-fertilization (dpf) Tg(igfbp5a:GFP) larvae. *s100a11* signals (magenta) colocalize with GFP-positive cells (green) in the yolk-sac region. Images are shown in lateral view, with anterior to the left and dorsal to the top. Scale bar, 50 μm.

To determine whether the *s100a11* gene is also enriched in Ca²⁺-transporting epithelial cells in other species, we analyzed available gill scRNA-seq datasets from Atlantic salmon (*Salmo salar*, a euryhaline ray-finned vertebrate) and the West African lungfish (*Protopterus annectens*, a lobe-finned vertebrate). A distinct cell population characterized by the selective expression of major components of the transcellular Ca²⁺ transport machinery genes, including *trpv6*, *slc8a1*, and/or *atp2b*, was identified in both species (Fig. S2). These cells are referred as epithelial Ca²⁺-absorbing cells (ECaCs) hereafter for consistency across species. As shown in Fig. S2B and S2D, *s100a11* mRNA is highly enriched in ECaCs of Atlantic salmon and lungfish. Interestingly, the *s100g*/calbindin-D9k gene is also enriched in lungfish ECaCs, but not in salmon ECaCs or zebrafish NaR cells (Fig. S2B, 2D; Fig. S1 and Fig. 1B and 1D). In addition to ECaCs, our analysis also identified NHE and SLC26 cells, two additional ionocyte types, in the Atlantic salmon gills, and VHA (vacuolar-type H⁺-ATPase)-rich cells, another ionocyte cell type, in lungfish gills (Fig. S2C). Salmon NHE ionocytes express *slc9a3* (Na⁺/H⁺ exchanger 3, NHE3), which exchanges sodium and protons across the cell membrane, while SLC26 cells highly express *slc26a6* (solute carrier family 26 member 6) (Breves & Shaughnessy, 2024; Hiroi & McCormick, 2012; Kikuchi et al., 2024; Leguen et al., 2015; Takvam et al., 2021). Lungfish VHA-rich ionocytes are thought to contribute to acid-base regulation (Gilmour et al., 2007; Ip et al., 2022). Collectively, these results reveal *s100a11* as an evolutionarily conserved molecular feature of ECaCs in ray-finned and lobe-finned vertebrates.

To determine whether *S100A11* is expressed in mammalian ECaCs and compare it with the canonical *S100G* and *CALB1*, we analyzed available human and mouse intestine and kidney datasets. In both humans and mice, *S100G* is robustly expressed in enterocytes in the intestine (Fig. S3), while *CALB1* is highly expressed in renal epithelial cells located in the distal convoluted tubule segment 2 (DCT2), connecting tubule (CNT), DCT1, type B intercalated cells and principal cells (cell cluster 2 in human) (Fig. S4). In comparison, *S100A11* transcript is detected in almost all cell types in the human intestine, although its expression levels in human enterocytes is not as high as *S100G* (Fig. S3B). In the mouse intestine, *S100a11* transcript is low in intestinal enterocytes, but highly enriched in cytotoxic T cell (clusters 0 and 24) (Fig. S3D). In human and mouse nephrons, *S100A11* transcript is detected in nearly all cell types, but its levels in DTC2, CNT, and DCT1, and intercalated cells are lower than *CALB1* transcript (Fig. S4B and S4D). These results suggest that while *S100A11* is expressed in the mammalian intestinal and renal ECaCs, its expression levels are relatively low. Our single cell analysis results also confirmed previous reports that *S100G* and *CALB1* mRNA are prominently expressed in mammalian enterocytes and renal ECaCs.

### S100a11 regulates transcellular Ca²⁺ transport, calcium homeostasis and bone mineralization in vivo

S100A11 is a member of the S100 family of EF-hand proteins (Demou & Yatime, 2026; Kraemer et al., 2008; Réty et al., 2000). Biochemical studies suggest that calcium binding induces S100A11 conformational changes that regulate its interactions with intracellular proteins such as annexins (Chang et al., 2007; Dempsey et al., 2003; Réty et al., 2000). AlphaFold modeling predicts that zebrafish protein has a similar structure to their human counterpart in both the Apo and Ca^2+^-bound states. Each monomer has a N-terminal pseudo-EF-hand and C-terminal canonical EF-hand motifs with Ca²⁺-binding loops, supporting their possible role as an intracellular Ca^2+^ binding protein (Fig. S5).

To investigate the potential role of S100a11 in transcellular Ca²⁺ transport and body calcium homeostasis in vivo, we disrupted *s100a11* in Tg(*igfbp5a*:GCaMP7a) zebrafish using the CRISPR/Cas9-mediated F0 gene knockout technology (Kroll et al., 2021). This method converts injected embryos into biallelic knockouts with high penetration and allow for phenotype analysis. Successful knockout was confirmed by PCR analysis of genomic DNA from injected embryos (Fig. S6). Tg(*igfbp5a*:GCaMP7a) is a reporter zebrafish line in which the genetically encoded calcium indicator GCaMP7a is specially expressed in NaR cells (Xin et al., 2019). Deletion of *s100a11* significantly increased GCaMP7a signals in NaR cells (Fig. 2A-B). Additionally, acute treatment of Tg(*igfbp5a*:GCaMP7a) larvae with a known S100A11 inhibitor, demethylzeylasteral (DEM) (W. Li et al., 2023) significantly increased the GCaMP7a signal in NaR cells (Fig. 2C-D). Therefore, deletion or inhibiting S100a11 increases free Ca²⁺ levels in ECaC cytoplasm and supports a functional role of S100a11 in buffering Ca²⁺.

**Fig. 2.**
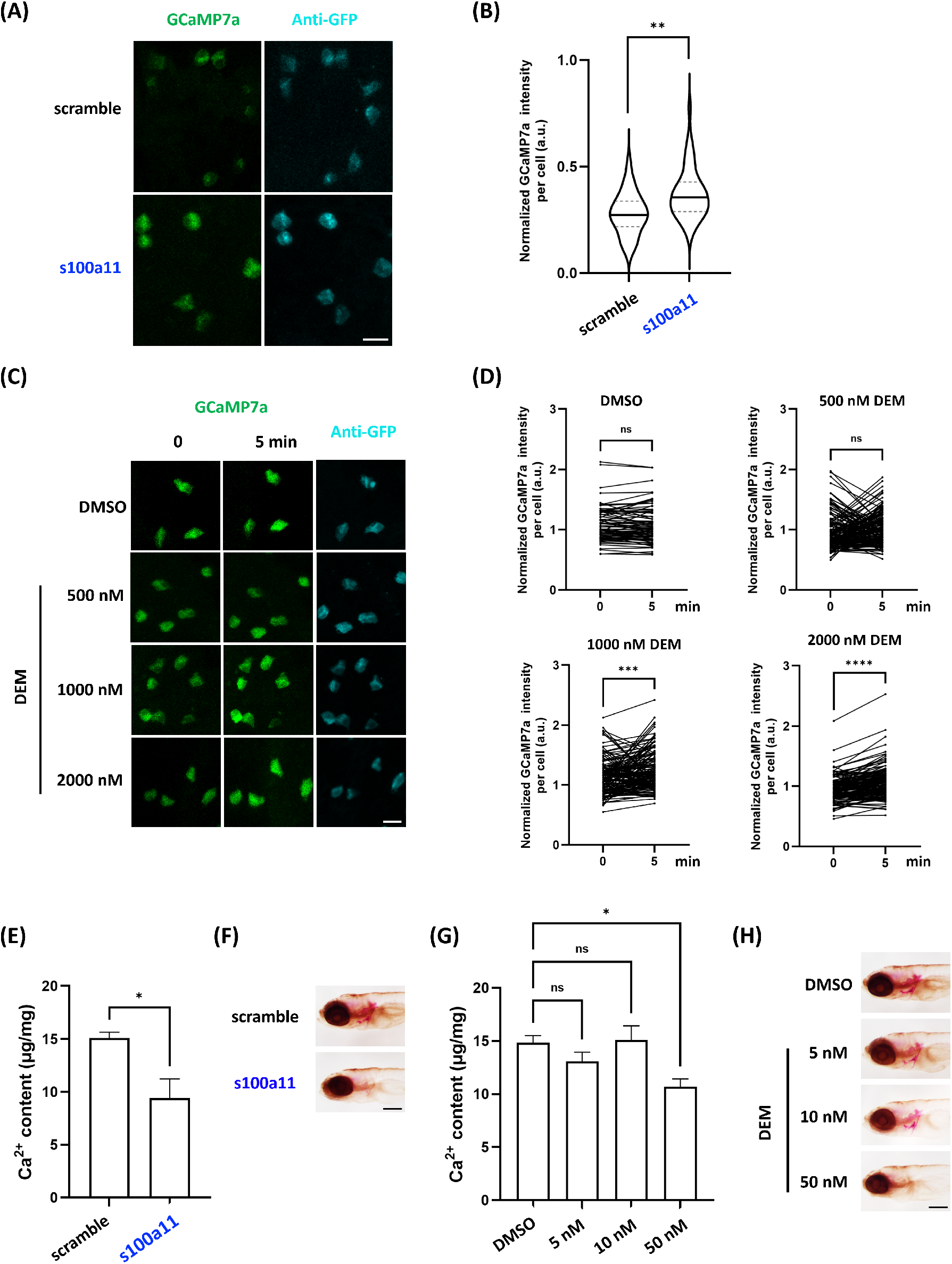
S100a11 regulates transcellular Ca²⁺ transport and systemic calcium homeostasis in vivo. (A–B) Loss of S100a11 increases cytosolic free Ca²⁺ levels in NaR cells. Tg(igfbp5a:GCaMP7a) embryos injected with scramble or *s100a11* targeting gRNAs and Cas9 protein were raised to 5 days post-fertilization (dpf) in in standard E3 medium. The mean GCaMP7a (green) signal intensity was measured in individual NaR cells and normalized by GFP protein levels measured by immunostaining (cyan) with an anti-GFP antibody in the same cells. Representative images are shown in (A). Quantified GCaMP7a values are shown in (B). n = 81-137 cells/group from 7-8 fish. Scale bar, 20 μm. Data are presented as mean ± SEM. \*\**p* < 0.01. (C-D) Inhibition of S100a11 increases cytosolic free Ca²⁺ levels in NaR cells. Tg(igfbp5a:GCaMP7a) larvae at 5 dpf were treated with DMSO or the indicated concentration of demethylzeylasteral (DEM) for 5 min. GCaMP7a (green) signal intensity in each NaR cells was measured and normalized by GFP protein levels measured by immunostaining (cyan) in the same cells. Representative images are shown in (C). Quantified GCaMP7a values are shown in (D). Scale bar, 20 μm. n = 77-147 cells/group from 5-8 fish, ns, not significant; \*\**p* < 0.01, \*\*\*\**p* < 0.0001. (E) Total body Ca^2+^ content in 7 dpf zebrafish larvae of the indicated groups. n = 5-7 independent biological replicates per group, with each replicate consisting of pooled larvae. Data are presented as means ± SEM. \**p* < 0.05. (F) Representative Alizarin red S–stained images showing skeletal mineralization in 7 dpf zebrafish larvae treated with the indicated concertation DEM. Scale bar, 0.5 mm. (G) Total body Ca^2+^ content in 7 dpf zebrafish larvae treated with the indicated concertation DEM from 3 to 7 dpf. n = 7-8 independent biological replicates per group, with each replicate consisting of pooled larvae. Data are presented as means ± SEM. ns, not significant; \**p* < 0.05. (H) Representative Alizarin red S–stained images showing skeletal mineralization in 7 dpf zebrafish larvae treated with the indicated concertation DEM. Scale bar, 0.5 mm.

Next, we measured to total body calcium content. Compared to the control group, the body calcium levels were significantly lower in both the F0 KO fish and DEM-treated fish (Fig. 2E, 2G). Likewise, Alizarin Red S staining revealed markedly reduced calcified bone in F0 KO fish and DEM-treated fish (Fig. 2F, 2H). These data suggest that S100a11 plays an indispensable role in transcellular Ca²⁺ transport and systemic Ca²⁺ homeostasis in vivo.

### *s100a11* expression does not increase in response to low Ca²⁺ stress or Vitamin D treatment

In zebrafish, calcium deficiency causes adaptive responses, including elevated *trpv6* expression and increased NaR cell proliferation (Dai et al., 2014; Liu et al., 2017). To determine whether calcium deficiency causes similar adaptive increase in *s100a11* expression, zebrafish larvae were transferred to low Ca²⁺ medium. While a robust 5.2 fold and 19 fold increases were detected in *trpv6* mRNA levels after 1 and 2 days (Fig. 3A), no increase was detected in *s100a11* mRNA levels after 1 day treatment (Fig. 3B). Two days of low Ca²⁺ treatment caused a 2.7 fold increase in *s100a11* mRNA levels (Fig. 3B). Because low-Ca²⁺ stress induced NaR cell proliferation, *trpv6* and *s100a11* mRNA levels were normalized by the *igfbp5a* mRNA level, a proxy of NaR cell number (Dai et al., 2014; Liu et al., 2017). As shown in Fig. 3C-D, while low Ca²⁺ medium treatment resulted in a 5 fold increased in *trpv6* mRNA/*igfbp5a* mRNA levels, it actually caused a modest (0.77 fold) but significant decrease in *s100a11* mRNA/igfbp5a mRNA levels at 5 dpf (Fig. 3D), suggesting that unlike *trpv6*, low Ca²⁺ stress does not increase *s100a11* expression in NaR cells. This was confirmed by *in situ* hybridization analysis showing that *s100a11* mRNA expression in NaR cells was reduced in response to low Ca²⁺ medium treatment (Fig. 3E-F).

**Fig. 3.**
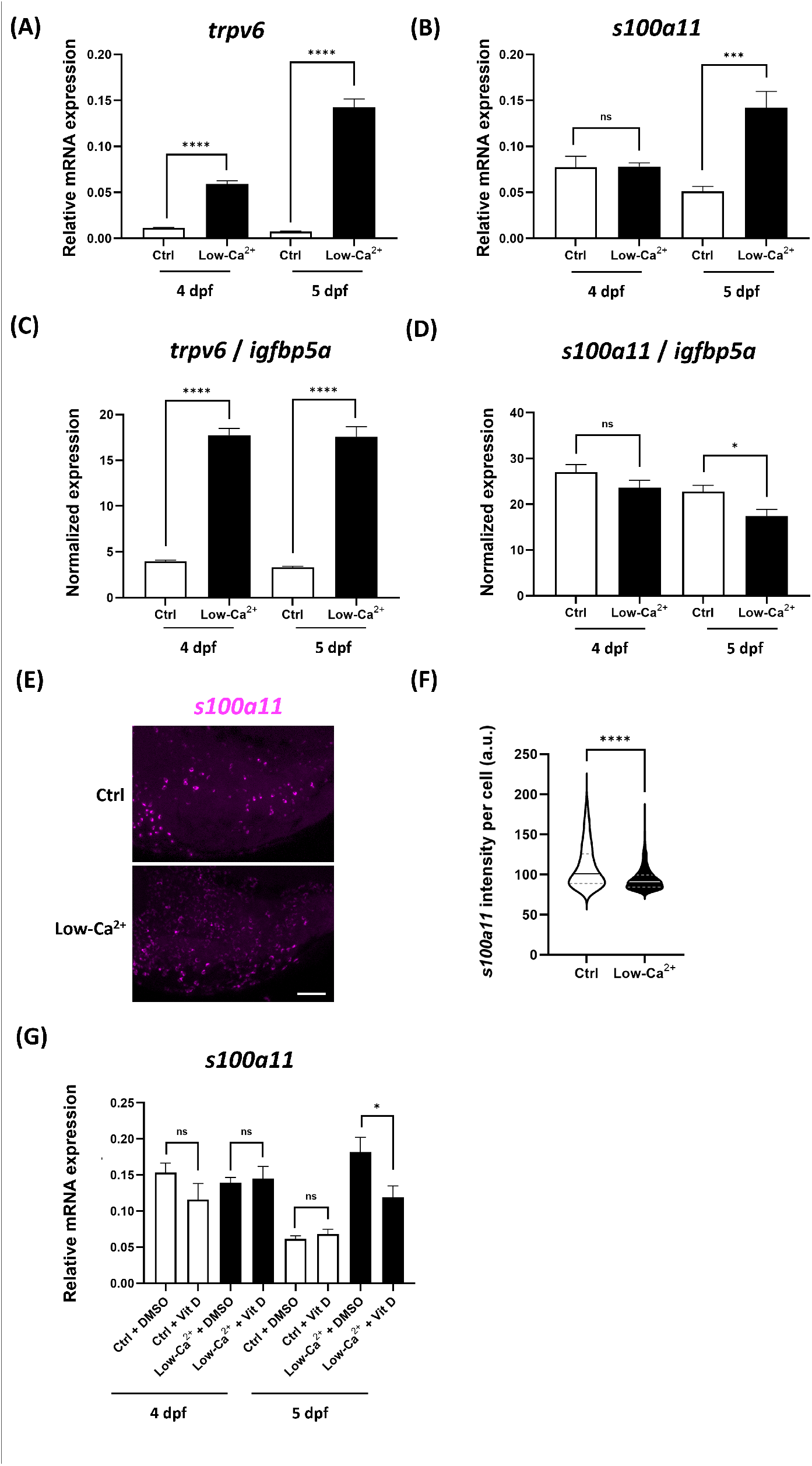
s100a11 expression does not show compensative increase in response to low Ca²⁺ stress or respond to Vitamin D. Wild-type zebrafish larvae were transferred to control medium (Ctrl) or low Ca^2+^ medium at 3 days post-fertilization (dpf). Samples were collected at the indicated time and subjected to quantitative PCR analysis. (A) Levels of *trpv6* mRNA normalized by the house keeping gene *rpl13a* mRNA levels. (B) Levels of *s100a11* mRNA normalized by the house keeping gene *rpl13a* mRNA levels. (C) Relative *trpv6* expression relative to *igfbp5a* mRNA levels. (D) Relative *s100a11* expression relative to *igfbp5a* mRNA levels. n = 4–5 independent biological replicates per group, with each replicate consisting of pooled larvae. Data are presented as mean ± SEM. ns, not significant; \**p* < 0.05, \*\*\*\**p* < 0.0001. (E) Low-Ca²⁺ stress decreases *s100a11* mRNA levels in NaR cells. Tg(igfbp5a:GFP) larvae were transferred to the control medium or low Ca^2+^ medium at 3 dpf. Two days later, they were subjected to whole-mount fluorescent *in situ* hybridization. Representative images of *s100a11* mRNA signal (magenta) in the yolk-sac region are shown. Lateral views with anterior to the left and dorsal up. Scale bar, 100 μm. (F) The mean fluorescence intensity of *s100a11* mRNA signals in NaR cells were quantified and shown. n = 960-1447 cells from a total of 12 fish in each group. Data shown are mean ± SEM. ns, not significant; \*\*\*\**p* < 0.0001. (G) Vitamin D treatment did not increase *s100a11* mRNA levels. Wild-type zebrafish larvae were transferred to control medium (Ctrl) or low Ca^2+^ medium at 3 dpf. Vehicle (DMSO, Ctrl) or 20 μg/l 1,25-dihydroxyvitamin D₃ (VitD) was added. Samples were collected at the indicated time and subjected to quantitative PCR analysis. Levels of *s100a11* mRNA were normalized by the house keeping gene *rpl13a* mRNA levels and shown as mean ± SEM. ns, not significant; \**p* < 0.05, = n = 4∼6.

Calcium deficiency increases vitamin D receptor (VDR)-mediated signaling in zebrafish (Lin & Hwang, 2016), and VDR signaling upregulates Calbindin D9k/D28k expression in mammals (Fuchs et al., 2025; Li et al., 1998). In addition, Calretinin (encoded by the *calb2* gene), another calbindin-like calcium binding protein, has been recently found to be a vitamin D-responsive gene that contributes to high-calcium tolerance in Jialing fish and zebrafish (Zhang et al., 2026). We therefore tested whether *s100a11* is also regulated by Vdr signaling. For this, zebrafish larvae were raised in normal and low Ca²⁺ medium and treatment with 1,25-dihydroxyvitamin D₃ (Fig. 3G). One day Vitamin D treatment did not alter in *s100a11* mRNA levels in either medium group (Fig. 3G). While two day treatment did not increase *s100a11* mRNA levels in the normal Ca²⁺ medium group, it caused a significant decrease in *s100a11* mRNA levels in the low Ca²⁺ medium group (Fig. 3G).

### S100a11 promotes low Ca²⁺ stress-induced adaptive cell proliferation via Akt signaling

We next asked whether S100a11 is involved in the adaptive epithelial proliferative response associated with low Ca²⁺ stress using Tg(igfbp5a:GFP) fish, a transgenic reporter line in which NaR cells are labeled by GFP, allowing real-time visualization and quantification of NaR cell proliferation (Liu et al., 2017). As previously reported (Liu et al., 2017; Liu et al., 2018), low Ca²⁺ medium treatment caused a significant increase in NaR cell number and concurrent increase in proliferation (Fig. 4A-C). In *s100a11* F0 knockout fish, these increases were significantly impaired (Fig. 4A-C).

**Fig. 4.**
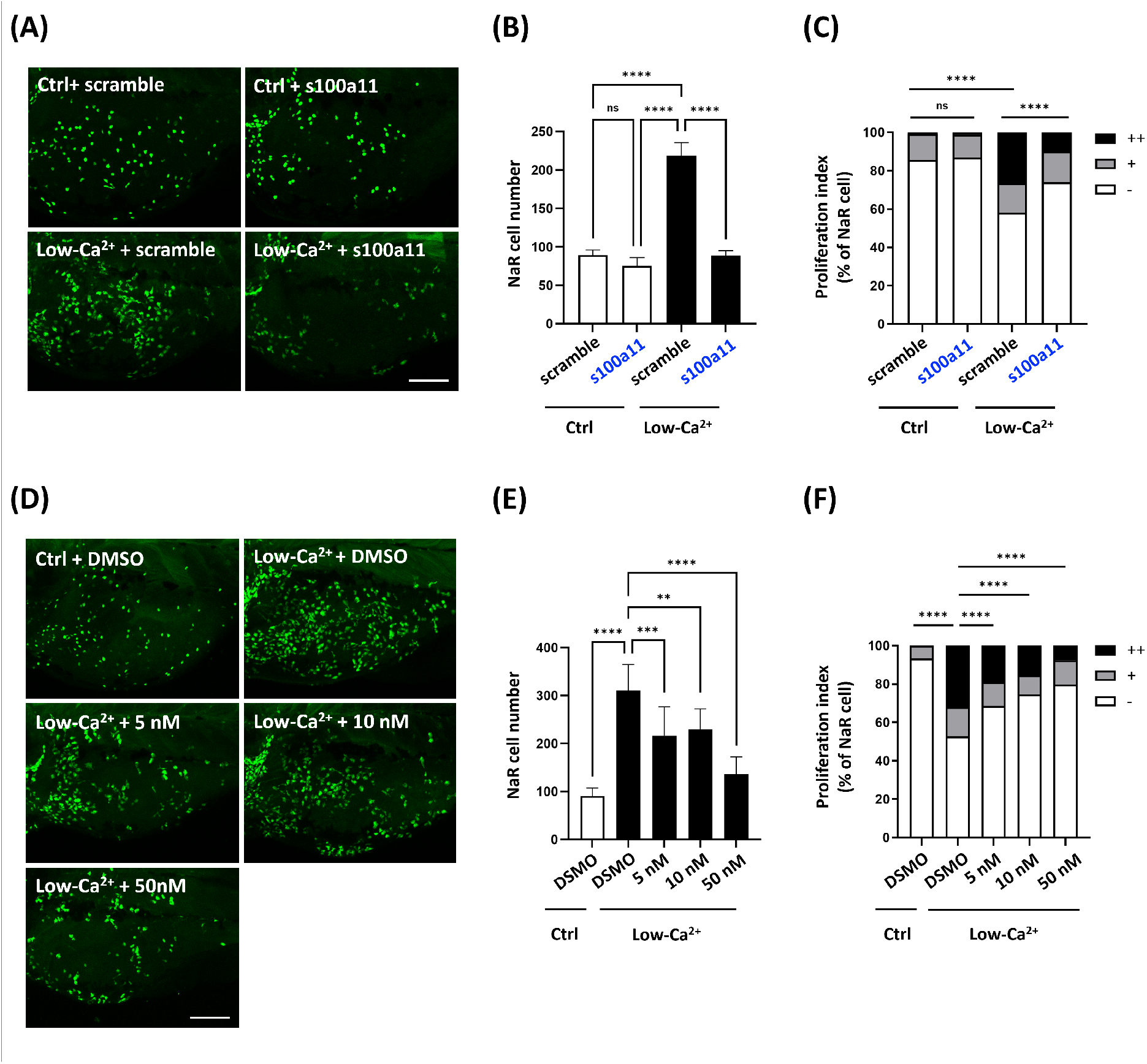
S100a11 is required for low-Ca²⁺-induced NaR cell proliferation. (A–C) Tg(igfbp5a:GFP) embryos injected with the indicated gRNAs and Cas9 protein were raised to 3 days post-fertilization (dpf) and transferred to the control medium (Ctrl) or low Ca^2+^ medium. Two days later, NaR cells in the yolk-sac region in each fish were analyzed. Representative images are shown in A, quantified results in B, and the NaR cell proliferation index is shown in C. n = 10-18 fish per group. (D–F) Demethylzeylasteral (DEM) inhibits NaR cell proliferation. Tg(igfbp5a:GFP) embryos were transferred to the control (Ctrl) medium or low Ca^2+^ medium at 3 dpf. DEM was added at the indicated concentrations, and solutions were changed daily. Two days later, NaR cells in the yolk-sac region in each fish were analyzed. Representative images are shown in D, quantified results in E, and the NaR cell proliferation index in F. n = 10 fish per group. Representative images are lateral views with anterior to the left and dorsal up. Scale bars, 100 μm. Data in B and E are presented as mean ± SEM. In C and F, the proliferation index is expressed as the percentage of total NaR cells analyzed. NaR cells that did not divide, divided once, or divided twice were scored as −, +, and ++, respectively. ns, not significant; \**p* < 0.05, \*\**p* < 0.01, \*\*\**p* < 0.001, \*\*\*\**p* < 0.0001.

Likewise, DEM treatment reduced low Ca²⁺ stress-induced increases in NaR cell number and proliferation in a dose-dependent manner (Fig. 4D-F), suggesting that S100a11 is indispensable for the low Ca²⁺ stress-induced adaptive cell proliferation.

Previous studies have shown that low Ca²⁺ stress-induced NaR cell proliferation is regulated by Akt signaling (Dai et al., 2014; Liu et al., 2017). In agreement, low Ca²⁺ medium treatment resulted in a robust and highly significant increase in the number of pAkt-positive NaR cells. This increase was significantly reduced in *s100a11* F0 knockout fish (Fig. 5A). Likewise, DEM treatment had a similar effect (Fig. 5B).

**Fig. 5.**
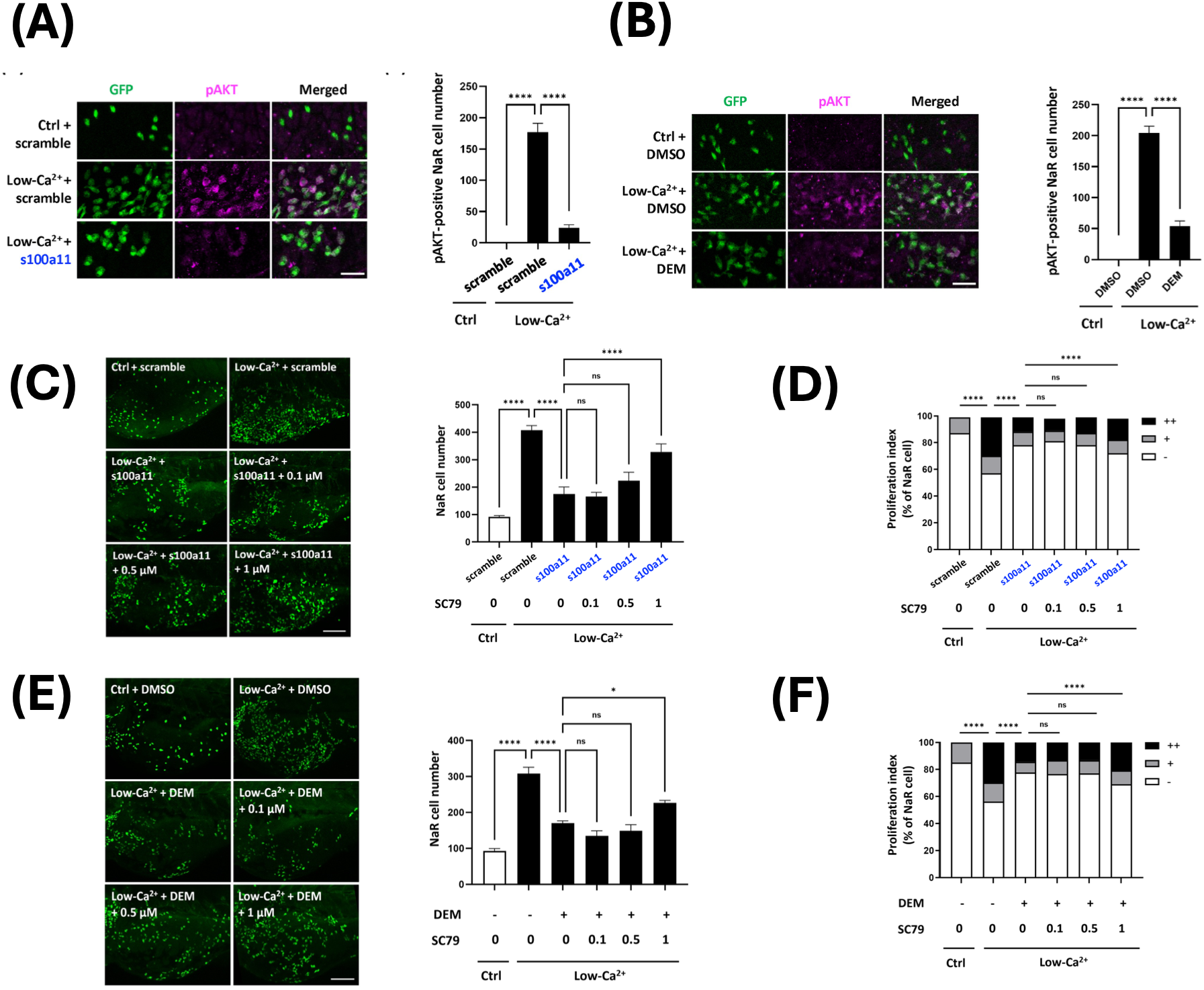
Akt signaling mediates the action of S100a11 in low Ca²⁺ stress-induced NaR cell proliferation. (A) Tg(igfbp5a:GFP) embryos injected with the indicated gRNAs and Cas9 protein were raised to 3 days post-fertilization (dpf) and transferred to the control (Ctrl) medium or low-Ca^2+^ medium. Two days later, they were subjected to phospho-Akt immunostaining. Representative images are shown in the left panel, and the quantified results are show in the right panel. n = 10–15 fish per group. Scale bar = 20 µm. (B) Effect of Demethylzeylasteral (DEM). Tg(igfbp5a:GFP) larvae were transferred to the control medium (Ctrl) or low Ca^2+^ medium at 3 dpf. DEM (50 nM) was added, and treatment solutions were changed daily. Two days later, larvae were subjected to phospho-Akt immunostaining. Representative images are shown in the left panel, and the quantified results in the right. n = 12–20 fish per group. Scale bar = 20 µm. (C) Tg(igfbp5a:GFP) embryos injected with the indicated gRNAs and Cas9 protein were raised to 3 days post-fertilization (dpf) and transferred to the control medium (Ctrl) or low Ca^2+^ medium. The Akt activator SC79 was added at the indicated concentrations, and treatment solutions were changed daily. Two days later, NaR cells in the yolk-sac region in each fish were analyzed. Representative images are shown in the left panel, quantified results in the right panel. (D) The NaR cell proliferation index of experiment described in C was determined and shown as the percentage of total NaR cells analyzed. NaR cells that did not divide, divided once, or divided twice were scored as −, +, and ++, respectively. n = 8-13 fish per group. (E) Tg(igfbp5a:GFP) larvae were transferred to control medium (Ctrl) or low Ca^2+^ medium at 3 dpf. Demethylzeylasteral (DEM) and SC79 were added at the indicated concentrations, and treatment solutions were changed daily. Two days later, NaR cells in the yolk-sac region in each larva were analyzed. Representative images are shown in the left, and quantified cell numbers in the right panel. (F) The NaR cell proliferation index of experiment described in E was determined and shown as the percentage of total NaR cells analyzed. n = 8–10 fish. Data shown are presented as mean ± SEM. In C and F, ns, not significant; \**p* < 0.05, \*\**p* < 0.01, \*\*\*\**p* < 0.0001. Representative images are lateral views with anterior to the left and dorsal up. Scale bars, 100 μm.

If S100 promotes adaptive NaR cell proliferation via Akt signaling, then activation of Akt in S100a11 F0 knockout fish should restore low Ca²⁺ stress-induced cell proliferation. Indeed, addition of the Akt activator SC79 increased NaR cell number and NaR cell proliferation rate in *S100a11* F0 knockout fish (Fig. 5C-5D). Co-treatment of fish with SC79 with DEM partially restored cell number and cell proliferation (Fig. 5E-F). Together, these results argue strongly that S100a11 promotes adaptive NaR cell proliferation under Ca²⁺ stress and this action is mediated at least in part through Akt signaling.

## Discussion

In this study, we identify S100a11 as a key component of transcellular Ca²⁺ transport in several bony vertebrates. We show that S100a11 is a conserved EF-hand Ca²⁺-binding protein highly and specifically expressed in ECaCs of zebrafish, Atlantic salmon and lungfish. Genetic, pharmacological, and biochemical analysis results in zebrafish suggest that S100a11 is indispensable in transcellular calcium transport and systemic calcium homeostasis in vivo. Furthermore, we uncover a previously unrecognized role for S100a11 in regulating adaptive epithelial proliferation in response to calcium deficiency, revealing a new mechanism by which an intracellular calcium-binding protein contributes to calcium homeostasis regulation.

A major challenge for ECaCs is that Ca²⁺ serves both as a cargo of the transcellular transport pathway as well as an important intracellular signaling molecule and a second messenger (Clapham, 2007; Hoenderop et al., 2005). In the classical model, calbindin D9k and D28k are proposed to function as Ca²⁺ buffers that prevent excessive accumulation of free Ca²⁺ in the cytoplasm while facilitating intracellular Ca²⁺ diffusion toward basolateral extrusion systems (Eisner et al., 2023; Feher et al., 1992; Hoenderop et al., 2005). It has become evident that this textbook view does not apply to many animals in which these canonical calbindins are absent from ECaCs in these species. In this study, we provide multiple lines of evidence suggest that S100a11 functions as a key intracellular calcium-binding protein involved in transcellular Ca²⁺ transport in zebrafish and likely other vertebrate species. First, cross-species single-cell transcriptomic analyses revealed that S100a11 is robustly enriched in ECaCs in zebrafish, salmon, and lungfish gills. This is confirmed by *in situ* hybridization analysis in larval zebrafish and supported by the fact the s100a11 is exclusively expressed in adult zebrafish gills where ECaCs are located. AlphaFold modeling predicts that zebrafish S100a11 is a structurally conserved EF-hand protein capable of Ca²⁺-binding. Importantly, genetic knockout of S100a11 in zebrafish increased intracellular free Ca²⁺ levels in ECaCs, while it lowered whole-body calcium content and reduced calcified bone mass in vivo. Pharmacological inhibition of S100a11 had similar effects. The elevated free cytosolic Ca²⁺ levels in ECaCs, together with reduced Ca²⁺ deposition in skeletal tissues and lower total body Ca²⁺ content in S100a11 deficient animals, strongly supports that S100a11 acts as Ca²⁺ buffers in ECaCs, promotes transcellular Ca²⁺ transport, and regulates Ca²⁺ homeostasis and bone mineralization in zebrafish.

Our cross-species analyses reveal substantial differences in the calcium binding protein repertoire. In zebrafish and Atlantic salmon, two ray-finned fish species, *s100a11* is predominantly expressed in ECaCs, whereas in lungfish, a lobe finned vertebrate, both *s100a11* and *s100g* are highly enriched in these cells. In mammals, by contrast, *S100A11* is broadly expressed in many cell types in the intestine and kidney, while calbindin-D28k is predominantly associated with mammalian kidney ECaCs and calbindin-D9k in mammalian intestinal enterocytes. These findings highlight substantial species- and tissue-specific differences in the expression of calcium-binding proteins, suggesting that distinct calcium binding proteins may have been recruited to support transcellular calcium transport during vertebrate evolution. In support of this view, a recent study by Zhang et al (2026) demonstrated that reduced vitamin D receptor signaling and the downregulation of the calcium binding protein Calb2a can contribute to high-calcium tolerance in Jialing fish (Zhang et al., 2026), providing an example on how calcium transport-regulatory mechanisms may be modified to enable animals to maintain calcium homeostasis across diverse habitats. Our work on S100a11 adds another perspective. S100a11 differs from the classical calbindins and Calb2a in several important ways. *s100a11* expression does not increase in response to vitamin D treatment. In fact, prolonged vitamin D treatment reduced *s100a11* mRNA levels in NaR cells. Calcium deficiency does not increase *s100a11* mRNA expression, either. Furthermore, published phylogenetic analyses place S100A11 in a distinct evolutionary clade from the classical calcium-binding proteins CALB1, S100G, and CALB2 (Moncrief et al., 1990; Zimmer et al., 2013), indicating that S100a11 may represents a distinct evolutionary solution for intracellular calcium handling and transport.

Another novel finding made in this study is that S100a11 regulates low Ca²⁺ stress-induced adaptive epithelial proliferation via Akt signaling. Mature zebrafish NaR ionocytes can re-enter the active cell cycle in response to low Ca²⁺ stress (Dai et al., 2014; Liu et al., 2017). This adaptive proliferation allows the epithelium to adjust its cellular capacity to environmental Ca²⁺ availability. Previous studies have revealed that Trpv6 is a constitutive open calcium channel that mediates constant Ca²⁺ influx to maintain cellular quiescence through Pp2a-dependent suppression of Akt signaling (Xin et al., 2021; Xin et al., 2019). Low Ca²⁺ stress-induced adaptive proliferation involves ER Ca²⁺ release and CaMKK-dependent Akt activation (Xin et al., 2021; Xin et al., 2019). The results of this study identify S100a11 as an additional component of this cell-autonomous regulatory loop. S100a11 knockout and inhibition attenuated low Ca²⁺ stress-induced Akt phosphorylation and adaptive NaR cell proliferation. Notably, treatment with the Akt activator SC79 rescued the proliferation defect caused by s100a11 deletion and inhibition, providing strong evidence that Akt activation acting downstream of S100a11. A previous study in human endometrial cells reported that S100A11 predominantly localizes to the ER and contributes to the regulation of Ca²⁺ uptake into and release from intracellular stores (Liu et al., 2012). This observation provides a potential mechanistic connection between S100a11 and the previously reported ER Ca²⁺–CaMKK–Akt pathway in NaR cells (Xin et al., 2021). Alternatively, S100a11 may modulate intracellular Ca²⁺ dynamics that regulate the balance between Akt phosphorylation and dephosphorylation. Given the established role of Ca²⁺-dependent Pp2a activity in suppressing Akt signaling, altered intracellular calcium handling may also affect this regulatory balance. S100a11 may have other mode of action. It has been reported that human S100A11 undergoes Ca²⁺-dependent conformational changes that enable its interactions with target proteins such as Annexin (Dempsey et al., 2003; Réty et al., 2000; Schwaller, 2020). In human prostate cancer cells, Orai1-dependent Ca²⁺ entry promotes TRPV6 translocation to the plasma membrane through an Annexin A1-dependent pathway with its interacting partner S100A11 (Raphaël et al., 2014). It is plausible that S100a11 may similarly regulate the trafficking of Ca²⁺ transporters such as epical Trpv6 or basolateral Ncx and Pmca. Future studies are needed to find out the mechanism by which S100a11 regulating Akt signaling activity.

In conclusion, our findings identify S100a11 as a new component of an evolutionarily diverse repertoire of intracellular Ca²⁺-binding proteins that support epithelial Ca²⁺ transport beyond the classical calbindin D9k/D28k. The enrichment of *s100a11* in both zebrafish and salmon ECaCs, together with the co-expression of *s100a11* and *s100g* in lungfish ECaCs, suggests that different vertebrate epithelia may employ distinct combinations of intracellular Ca²⁺-binding proteins to support transcellular Ca²⁺ transport. Furthermore, the involvement of S100a11 in adaptive proliferation highlights a previously unrecognized role for intracellular Ca²⁺ binding proteins in coordinating epithelial transport functions with cellular plasticity in response to calcium scarcity. These findings provide new insights into how transporting epithelia integrate calcium homeostasis with cellular plasticity to adapt to changing environmental and physiological conditions.

## Materials and Methods

### Chemical and reagents

Chemicals and reagents were purchased from Fisher Scientific unless stated otherwise. Demethylzeylasteral (DEM) was purchased from MedChemExpress (Monmouth Junction, NJ, USA). Dimethyl sulfoxide (DMSO) and methanol were purchased from Sigma-Aldrich (St. Louis, MO, USA). SC79 and the phospho-Akt (Ser473) rabbit monoclonal antibody was purchased from Cell Signaling Technology. The GFP chicken polyclonal antibody and Alexa Fluor 568-conjugated anti-rabbit IgG and Alexa Fluor 647-conjugated anti-chicken IgY secondary antibodies were purchased from Thermo Fisher Scientific. The MEGAshortscript T7 Transcription Kit was purchased from Thermo Fisher Scientific, and Cas9 protein from PNA Bio (Thousand Oaks, CA, USA), Taq DNA Polymerase from New England Biolabs (Ipswich, MA, USA), and the pGEM-T Easy Vector from Promega (Madison, WI, USA). SYBR Green reagent was purchased from Bio-Rad Laboratories (Hercules, CA, USA). The Calcium Assay Kit was purchased from Cayman Chemical (Ann Arbor, MI, USA).

### Animals

Zebrafish (*Danio rerio*) were maintained according to standard guidelines (Westerfield, 2007). The Tg(igfbp5a:GFP) and Tg(igfbp5a:GCaMP7a) zebrafish lines were previously generated (Liu et al., 2017; Xin et al., 2019). Embryos were obtained by natural mating. All zebrafish experiments were conducted in accordance with protocols approved by the University of Michigan Institutional Animal Care and Use Committee (IACUC).

### Processing of single-cell and single-nucleus RNA-sequencing data

All single-cell RNA-sequencing (scRNA-seq) and single-nucleus RNA-sequencing (snRNA-seq) count matrices analyzed in this study were obtained from previously published datasets available through the GEO database. Zebrafish (*Danio rerio*) gill scRNA-seq data were obtained from two publicly available datasets, GSE198044 and GSE130487 (Jiang et al., 2021; Pan et al., 2022). For GSE198044, gill samples GSM5936453 were included in the analysis. For GSE130487, gill samples GSM5924277, GSM5924278, and GSM5924279 were included in the analysis. Data from the two datasets were integrated using the Seurat R package (version 5.3.1) (Hao et al., 2024). GSE130487 contains samples from multiple adult zebrafish tissues, including eye, brain, gill, heart, liver, intestine, pancreas, kidney, spleen, swim bladder, muscle, skin, testis, ovary, caudal fin, and blood. All 55 adult samples in GSE130487 were included in the analysis. The adult dataset was used to compare average *s100a11* expression across tissues (Jiang et al., 2021). The zebrafish embryonic and larval scRNA-seq dataset GSE223922 was also analyzed, with samples GSM7006764– GSM7006807, GSM7006812–GSM7006813, and GSM7006816–GSM7006821 included in the analysis, corresponding to developmental stages between 24 and 120 hours post-fertilization (hpf) (Sur et al., 2023). Atlantic salmon (*Salmo salar*) gill snRNA-seq data were obtained from GSE166686, with samples GSM5077822 and GSM5077823 included in the analysis (West et al., 2021). West African lungfish (*Protopterus annectens*) gill scRNA-seq data were obtained from GSE240094 (Zhang et al., 2023). Human duodenum scRNA-seq data were obtained from GSE315138, with samples GSM9421934 and GSM9421935 included in the analysis (Johnson et al., 2026). Human kidney scRNA-seq data were obtained from GSE183276, with samples GSM5554497–GSM5554516 included in the analysis (Lake et al., 2023). Mouse duodenum scRNA-seq data were obtained from GSE112946, with sample GSM3477499 included in the analysis (Chen et al., 2019). Mouse kidney scRNA-seq data were obtained from GSE254568, with sample GSM8046237 included in the analysis (Fuchs et al., 2025).

All datasets were processed and analyzed using Seurat. Following quality control and filtering, gene expression data were normalized using the LogNormalize method. Highly variable genes were identified, followed by data scaling and principal component analysis (PCA). Batch effects were corrected using Harmony, and Uniform Manifold Approximation and Projection (UMAP) was used to visualize cell distributions and identified cell populations. Marker genes for each cell cluster were identified using the Seurat FindAllMarkers function. Cell types were assigned based on the expression of established marker genes together with the overall transcriptional profiles of individual clusters. Selected genes were visualized using the Seurat FeaturePlot function to examine their expression patterns across individual cells and cell populations. The DotPlot function was used to compare selected genes across annotated cell types. In DotPlot visualizations, dot size represents the percentage of cells expressing a given gene, whereas color intensity represents its scaled average expression within each cell type. These analyses were used to characterize the transcriptional profiles of identified cell populations and to compare the expression patterns of genes of interest across cell types.

### CRISPR/Cas9-mediated F0 gene deletion

Three gRNAs targeting the *s100a11* gene were designed using CHOPCHOP (Labun et al., 2019) and synthesized by in vitro transcription using the MEGAshortscript™ T7 Transcription Kit (Thermo Fisher Scientific, Waltham, MA, USA). The following sequences were used: *s100a11* gRNA-1: 5’-GTTCAAGGCTTATGCTGGGA -3’; *s100a11* gRNA-2: 5’-CATCCAATGAGCTCATGAGA -3’; *s100a11* gRNA-3: 5’-CCAGTTACCAAACTTTGTAA -3’; scramble gRNA-1: 5’-CGTTAATCGCGTATAATACG -3’; scramble gRNA-2: 5’-CATATTGCGCGTATAGTCGC -3’; and scramble gRNA-3: 5’-GGCGCGTATAGTCGCGCGTA -3’. A mixture of the three gRNAs and Cas9 protein (PNA bio, Thousand Oaks, CA, USA) was injected into one-cell-stage embryos following previous protocols (Kroll et al., 2021; Wu et al., 2018; Xin & Duan, 2018). Injected embryos were raised in standard E3 embryo medium (Westerfield, 2007), unless otherwise specified, until desired developmental stages. The genome-editing activity of the *s100a11* gRNAs was validated by PCR detection of large genomic deletions resulting from simultaneous Cas9 cleavage at two gRNA target sites (Fig. S6), followed by sequencing of the PCR products to confirm the deletions (Hoshijima et al., 2019; Xiao et al., 2013). Genomic DNA was isolated from pooled injected larvae according to our previously described protocol (S. Li et al., 2023). The following primers flanking the targeted region were used for PCR: *s100a11*-F: 5’-AGCCTCATCTTTAACTCTACATCTC -3’ and *s100a11*-R: 5’-CGTCAGCTGCCCATCATTA -3’. PCR amplification was performed using Taq DNA Polymerase (New England Biolabs, Ipswich, MA, USA) with an extension time of 12 s per cycle.

### Low-calcium and drug treatments

Zebrafish embryos were raised in standard E3 embryo medium (Westerfield, 2007) until 3 dpf. At 3 dpf, larvae were transferred to either control (0.2 mM Ca²⁺) or low-Ca²⁺ (0.001 mM Ca²⁺) medium and maintained for 2 days. Both media were prepared as previously described (Dai et al., 2014) and refreshed daily.

For pharmacological treatments, demethylzeylasteral (DEM; MedChemExpress, Monmouth Junction, NJ, USA) and SC79 (Cell Signaling Technology, Danvers, MA, USA) were dissolved in dimethyl sulfoxide (DMSO; Sigma-Aldrich, St. Louis, MO, USA) to prepare stock solutions, which were subsequently diluted to the indicated working concentrations. For acute DEM treatment, 5 dpf Tg(igfbp5a:GCaMP7a) larvae were exposed to 500, 1000, or 2000 nM DEM in E3 embryo medium for 5 min. For chronic DEM treatment, 3 dpf wild-type (WT) larvae were exposed to 5, 10, or 50 nM DEM in E3 embryo medium for 4 days. In separate experiments, 3 dpf Tg(igfbp5a:GFP) larvae were treated with DEM (5, 10, or 50 nM) and/or SC79 (0.1, 0.5, or 1 µM) in low-Ca²⁺ medium for 2 days. The final DMSO concentration was maintained at 0.05% in all drug-treatment groups, with 0.05% DMSO serving as the vehicle control. Treatment media were refreshed daily.

For Alizarin Red S staining and whole-body Ca²⁺ content measurements, larvae were collected at 7 dpf. For quantitative PCR (qPCR) analysis, larvae were collected at 3 dpf (before treatment) and at 4 and 5 dpf (after treatment). For staining and imaging experiments, larvae were collected at 5 dpf. NaR cells in the yolk-sac skin were imaged and quantified, and the NaR cell proliferation index was determined as previously described (Y. Li et al., 2023; Liu et al., 2017).

### In vivo cytosolic Ca^2+^ imaging

To assess cytosolic free Ca^2+^ level in NaR cells, the Tg(igfbp5a:GCaMP7a) embryos were collected and raised in standard E3 embryo medium (Westerfield, 2007) until 5 days post-fertilization (dpf). Live 5-dpf larvae were anesthetized and imaged using a Zeiss LSM 880 confocal microscope (Carl Zeiss Microscopy GmbH, Jena, Germany). GCaMP7a fluorescence was recorded from individual NaR cells under identical imaging settings across experimental groups. To normalize GCaMP7a fluorescence for differences in GCaMP7a protein abundance in each cell, the same larvae were fixed immediately after live imaging in 4% paraformaldehyde (Thermo Fisher Scientific, Waltham, MA, USA) and subjected to immunofluorescence staining using an anti-GFP antibody followed by an Alexa Fluor 647-conjugated secondary antibody (both from Thermo Fisher Scientific, Waltham, MA, USA). Because GCaMP contains a circularly permuted GFP moiety, the anti-GFP antibody was used to detect GCaMP protein abundance (Blandford et al., 2019; Muto et al., 2013). The same NaR cells analyzed during live imaging were subsequently identified and imaged in the fixed samples based on their position and morphology. The live GCaMP7a mean fluorescence intensity (MFI) of each NaR cell was normalized to its corresponding anti-GFP immunofluorescence. The resulting GCaMP7a/anti-GFP MFI ratio was used as an expression-normalized measure of cytosolic free Ca²⁺-dependent GCaMP7a fluorescence. Images were processed and quantified using Fiji (Schindelin et al., 2012).

## Alizarin Red S staining

Alizarin Red S staining was performed as previously described (Zhang et al., 2022). Zebrafish larvae at 7 dpf were fixed in 4% paraformaldehyde overnight at 4°C. Fixed larvae were dehydrated in 50% ethanol for 10 min and bleached in 1% H₂O₂/0.5% KOH for 10 min. Larvae were then stained with 0.04 mg/mL Alizarin Red S in 1% KOH for 3 h and transferred to 50% glycerol/0.25% KOH for imaging. Images were acquired using a stereomicroscope.

### Whole-body Ca^2+^ measurement

Zebrafish larvae at 7 dpf were pooled, weighed, rinsed with deionized water, and digested with 70% HNO₃. The digested samples were then diluted with deionized water and neutralized to approximately pH 7. Total Ca²⁺ content was measured using a commercial calcium assay kit (Cayman Chemical) according to the manufacturer’s instructions. Ca²⁺ content was calculated from a standard curve and normalized to body weight.

### Quantitative real-time PCR

Total RNA was extracted from pooled larvae and reverse transcribed into complementary DNA following a previously published protocol (Wang et al., 2009). Quantitative real-time PCR (qRT-PCR) was performed using a QuantStudio™ 3 Real-Time PCR System (Thermo Fisher Scientific, Waltham, MA, USA) with SYBR Green reagent (Bio-Rad Laboratories, Hercules, CA, USA).

Relative expression levels of target genes were normalized to *rpl13a*. The following primers were used: *s100a11*-F: 5’-GGTCAAATCCCAGTTACCAAAC -3’, *s100a11*-R: 5’-GTCAGCTGCCCATCATTATTC -3’, *igfbp5a*-F: 5’-GCTGCACGCTCTGCTTTAC -3’, *igfbp5a*-R: 5’-AATGGAACCTTGGCCTGAG -3’, *trpv6*-F: 5’-GGACCCTACGTCATTGTGATAC -3’, *trpv6*-R:5’-GGTACTGCGGAAGTGCTAAG -3’, *rpl13a*-F: 5’-CCTCGGTCGTCTTTCCGCTATTG -3’, and *rpl13a*-R: 5’-CAGCCTGACCCCTCTTGGTTTTG -3’.

### Whole-mount fluorescent *in situ* hybridization

Zebrafish Tg(igfbp5a:GFP) larvae were fixed in 4% paraformaldehyde (Thermo Fisher Scientific, Waltham, MA, USA) at 4°C for 1 day and subsequently treated with methanol (Sigma-Aldrich, St. Louis, MO, USA) overnight at −20°C. A complementary DNA fragment of zebrafish *s100a11* was amplified using the following primers: *s100a11*-F: 5’-ACTCCAGCCAGAACATCAC -3’ and *s100a11*-R: 5’-TTTATTTGCCATCACCTGCTTAG -3’. The amplified fragment was cloned into the pGEM-T Easy Vector (Promega Corporation, Madison, WI, USA). The resulting plasmid was used as a template for the synthesis of digoxigenin-labeled riboprobes. Whole-mount fluorescence *in situ* hybridization was performed according to a previously published protocol (Wang et al., 2015). Five dpf larvae were imaged using a Zeiss LSM 880 confocal microscope (Carl Zeiss Microscopy GmbH, Jena, Germany) and the *s100a11* fluorescence was recorded under identical imaging settings across experimental groups. Images were processed and quantified using Fiji (Schindelin et al., 2012).

### Whole-mount immunofluorescence staining

Larvae were fixed in 4% paraformaldehyde (Thermo Fisher Scientific, Waltham, MA, USA) at 4°C for 1 day. Whole-mount immunofluorescence staining was performed as previously described (Dai et al., 2014). The following primary antibodies were used: phospho-Akt (Ser473) rabbit monoclonal antibody (Cell Signaling Technology, Danvers, MA, USA) (Dai et al., 2014) and GFP chicken polyclonal antibody (Thermo Fisher Scientific, Waltham, MA, USA). The following secondary antibodies were used: anti-rabbit IgG (H+L) highly cross-adsorbed secondary antibody conjugated to Alexa Fluor™ 568 and anti-chicken IgY (H+L) highly cross-adsorbed secondary antibody conjugated to Alexa Fluor™ 647 (both from Thermo Fisher Scientific, Waltham, MA, USA).

### Protein structure prediction and visualization

The three-dimensional structures of zebrafish S100A11 were predicted using AlphaFold 3 (Abramson et al., 2024) through the AlphaFold Server (https://alphafoldserver.com/). Amino acid sequence of zebrafish S100a11 (UniProt: A5WW28) was submitted. Apo and Ca²⁺-bound structures were predicted in the absence or presence of four Ca²⁺ ions, respectively. The highest-ranked predicted model (model_0) was selected for visualization. Protein structures were visualized using UCSF ChimeraX (Pettersen et al., 2021).

### Statistical analysis

Statistical analyses were performed using GraphPad Prism 11 (GraphPad Software, San Diego, CA, USA). Data are presented as mean ± SEM. For cell-level measurements obtained from multiple cells within individual larvae, statistical significance was assessed using a nested *t*-test, with cells nested within larvae. Other comparisons between experimental groups were assessed using an unpaired two-tailed Student’s *t*-test, chi-square test, or one-way ANOVA followed by Tukey’s multiple-comparisons test, as appropriate. Differences were considered statistically significant at *p* < 0.05 or higher.

## Author contributions

Conceptualization, S.-W.S. and C.D.; methodology, S.-W.S. and H.X.; validation, S.-W.S., H.X.; formal analysis, S.-W.S., H.X., and C.D.; investigation, S.-W.S.; data curation, S.-W.S. and H.X.; writing—original draft preparation, S.-W.S., C.D.; writing—review and editing, S.-W.S. and C.D.; visualization, S.-W.S. and H.X.; supervision, C.D.; project administration, C.D.; funding acquisition, C.D. All authors have read and agreed to publish this version of the manuscript.

## Data availability

All study data are included in the article and/or SI Appendix.

## Acknowledgements

We thank Ms. Wei Lu, University of Michigan, for technical support in the cell proliferation assays.

## Supplemental Figures and legends

**Fig. S1.**
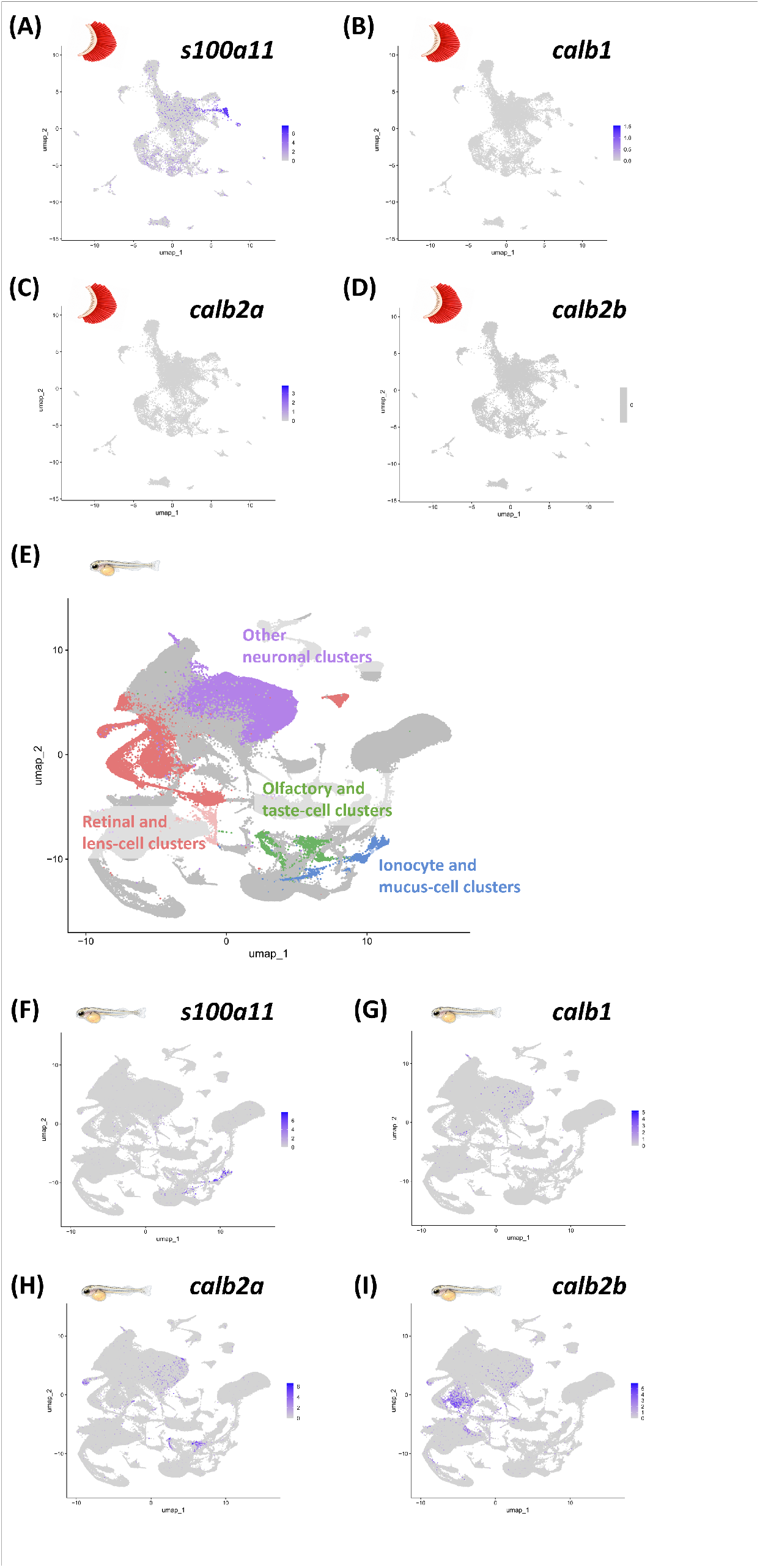
*s100a11* but not *calb1*, *calb2a*, *calb2b* transcripts are detected in zebrafish epithelial Ca^2+^-transporting cells (ECaCs, i.e., NaR cells). (A-D) Feature plot showing *s100a11*, *calb1*, *calb2a*, and *calb2b* expression in zebrafish gill cells. Each dot represents an individual cell. (E) Uniform manifold approximation and projection visualization of the whole zebrafish embryos and larval dataset. Each dot represents an individual cell. The ionocyte and mucus cell clusters are shown in Fig. 1C. (F-I) Feature plot showing *s100a11*, *calb1*, *calb2a*, and *calb2b* expression in zebrafish embryos and larvae. Each dot represents an individual cell.

**Fig. S2.**
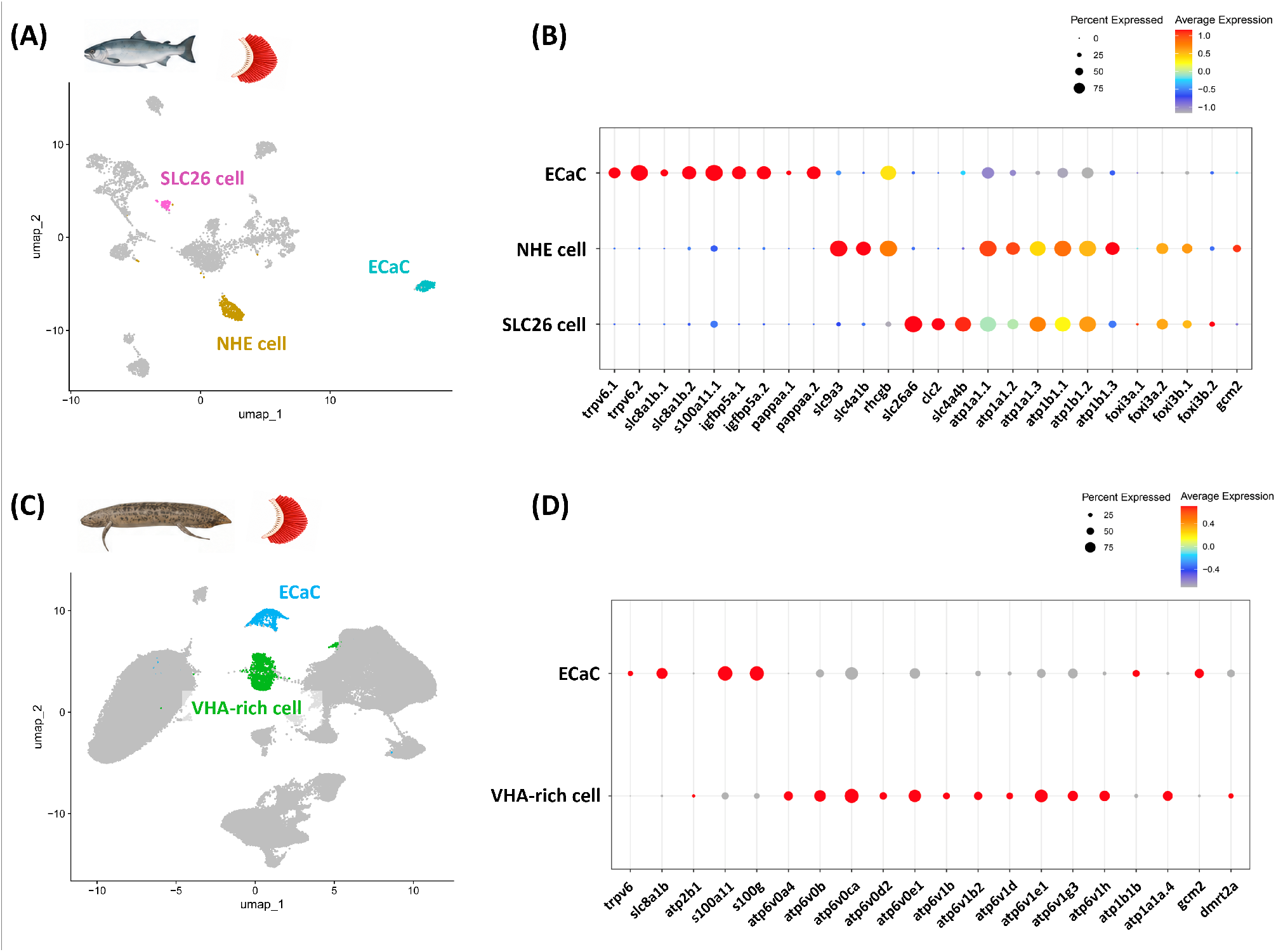
*s100a11* transcripts are specifically expressed in epithelial Ca^2+^-transporting cells (ECaCs) in Atlantic salmon and lungfish gills. (A) Uniform manifold approximation and projection (UMAP) visualization of the Atlantic salmon gill cell atlases. Each dot represents a single nucleus or cell. The three ionocyte cell clusters are labeled: ECaC, epithelial Ca^2+^-transporting cells; NHE, Na⁺/H⁺ exchanger expressing cells; SLC26, solute carrier family 26 (SLC26) cells. (B) Dot plot showing the expression of enriched genes in the three ionocyte cell types in adult Atlantic salmon gills. (C) UMAP visualization of the lungfish gill cell atlases. Each dot represents a single cell. The two ionocyte cell clusters are labeled: ECaC, epithelial Ca^2+^-transporting cells; and VHA-rich cell, VHA (vacuolar-type H⁺-ATPase)-rich cells. (D) Dot plot showing the expression of enriched genes in the two ionocyte cell types in adult lungfish gills.

**Fig. S3.**
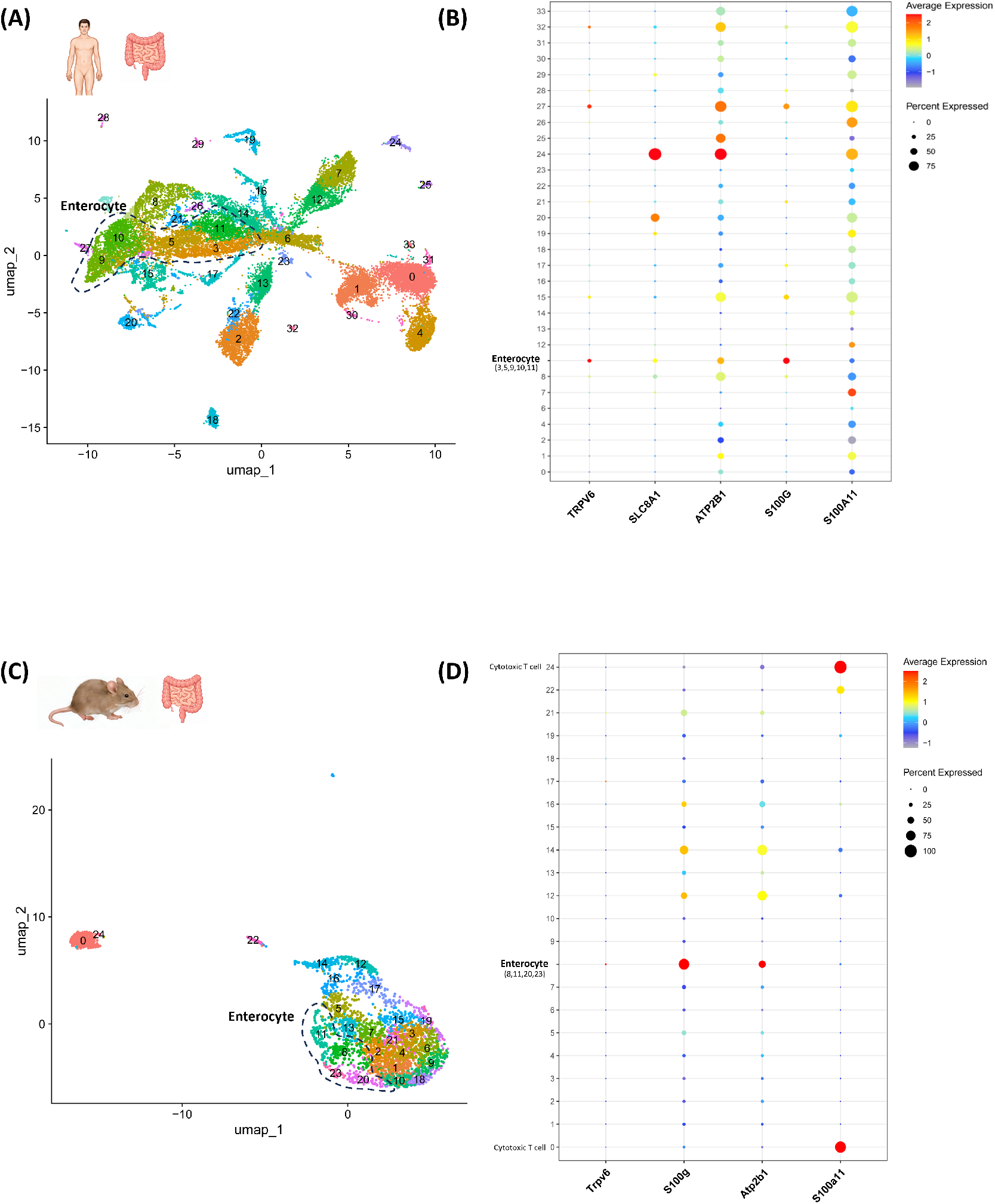
Distribution of *S100G* and *S100A11* expression in human and mouse intestinal cells. (A) Uniform manifold approximation and projection (UMAP) visualization of human intestinal cell atlases. Each dot represents a single cell. Enterocytes are labeled. (B) Dot plot showing transcellular Ca^2+^ transport gene expression in human intestinal cells. (C) UMAP visualization of mouse intestinal cell atlases. Each dot represents a single nucleus or cell. Enterocytes are labeled. (D) Dot plot showing transcellular Ca2+ transport gene expression in mouse intestinal cells.

**Fig. S4.**
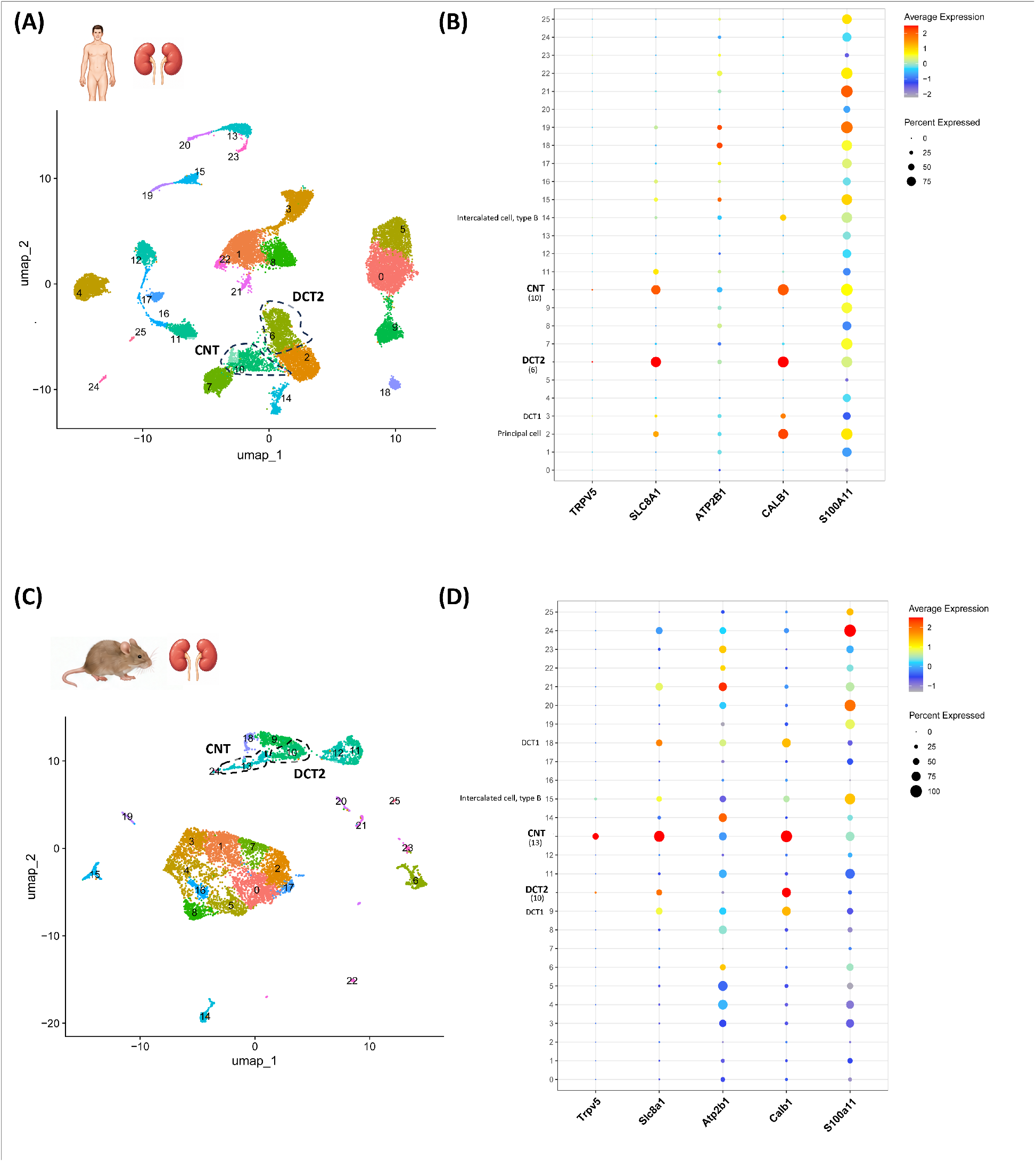
Distribution of *CALB1* and *S100A11* expression in human and mouse renal cells. (A) Uniform manifold approximation and projection (UMAP) visualization of human kidney cell atlases. Each dot represents a single cell. Major ECaCs are labeled: CNT, connecting tubule cells; DCT1 and 2: distal convoluted tubule segment 1 and 2 cells. (B) Dot plot showing transcellular Ca^2+^ transport gene expression in human renal cells. (C) UMAP visualization of mouse renal cell atlases. Each dot represents a single nucleus or cell. Major ECaC cells are labeled: CNT, connecting tubule cells; DCT1 and 2: distal convoluted tubule segment 1 and 2 cells. (D) Dot plot showing transcellular Ca^2+^ transport gene expression in mouse renal cells.

**Fig. S5.**
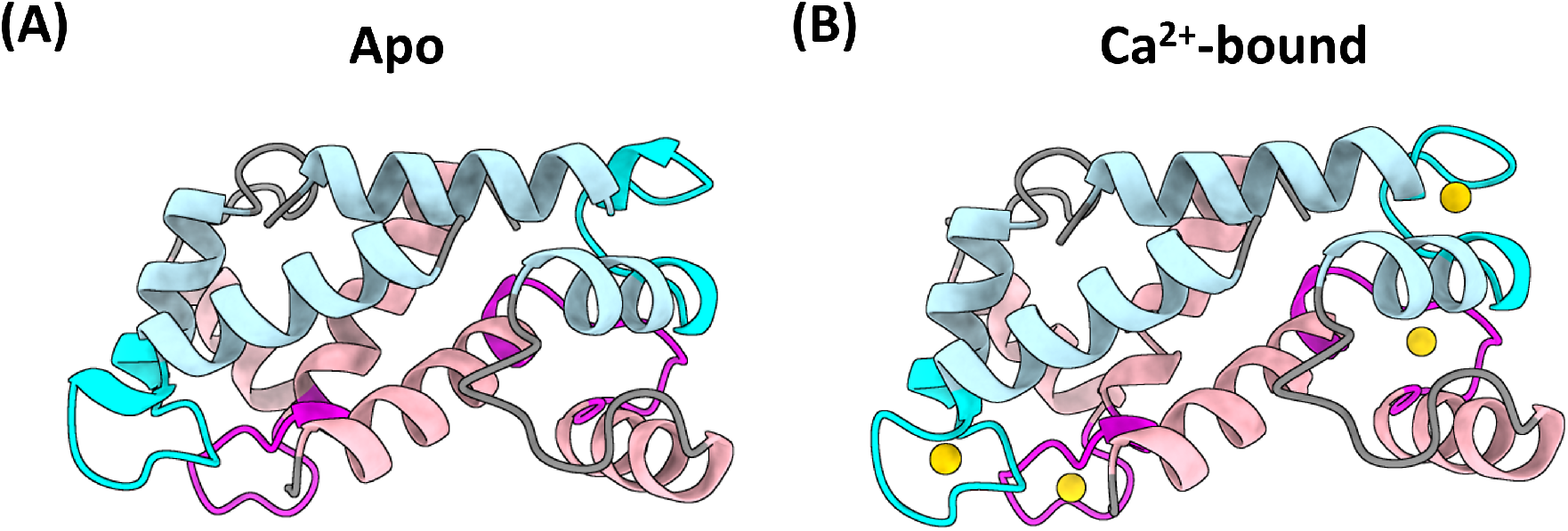
AlphaFold 3-predicted structures of zebrafish S100A11 homodimers. Predicted three-dimensional structures of zebrafish S100a11 homodimers in the absence (A) or presence (B) of Ca²⁺ ions. The N-terminal pseudo-EF-hand and C-terminal canonical EF-hand motifs are shown in light blue and light pink, respectively, with their putative Ca²⁺-binding loops highlighted in cyan and magenta. Other regions are shown in gray, and Ca²⁺ ions are represented as yellow spheres.

**Fig. S6.**
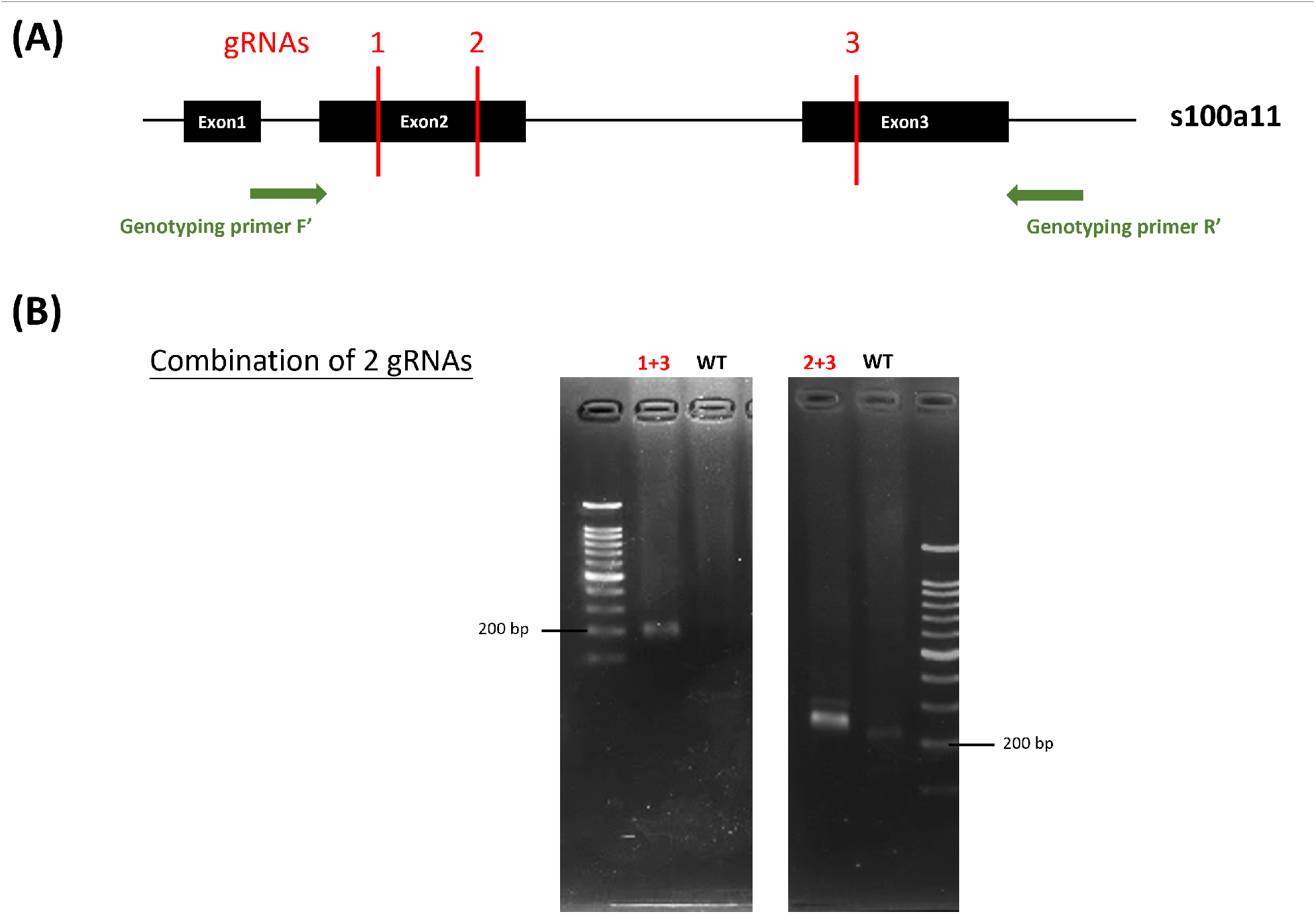
PCR validation of the genome editing. (A) Schematic diagram showing the three gRNA target sites in the *s100a11* locus and the positions of the genotyping primers flanking the targeted region. (B) PCR analysis of genomic DNA isolated from embryos injected with the indicated combinations of s100a11 targeting gRNAs and Cas9 protein. The combination of gRNAs 1 + 3 and 2 + 3 generated shortened PCR products, indicating successful genomic deletions. PCR was performed using a short extension time to preferentially amplify the deletion products, and the intact wild-type (WT) locus was not amplified under this condition. The detection of deleted products confirms the successful genome-editing.

